# DCAF7 Negatively Regulates DYRK1A Activity to Promote Cell-Cycle Progression

**DOI:** 10.64898/2026.12.15.774310

**Authors:** Miles W. Membreño, Vishnu Kumarasamy, Corbin E. Mitchell, Hanna S. Fleming, Nasreen C. Marikar, Rishika Dhiman, A. Gerd Müller, Erik S. Knudsen, Seth M. Rubin

## Abstract

Dual-specificity tyrosine-regulated kinase 1A (DYRK1A) promotes quiescence and negatively regulates cell-cycle entry through its phosphorylation of downstream effectors such as Cyclin D1, p27, p21, p53, and LIN52. DYRK1A is mutated in many cancers, and artificially increasing its expression slows cancer growth in some cases. DCAF7 has previously been shown to associate with DYRK1A and mediate DYRK1A’s interaction with substrates. In this study, we identify DCAF7 as a direct modulator of DYRK1A kinase activity and function in the cell cycle. *In vitro*, we demonstrate that recombinantly expressed DCAF7 and DYRK1A bind directly and that DCAF7 inhibits DYRK1A phosphorylation of key cell-cycle regulators. We find that DCAF7 knockdown leads to a reduction in S phase entry, which can be rescued by DYRK1A inhibition. Finally, we establish that the cell-cycle effects of DCAF7 depletion are additive with CDK4/6 inhibition and combination treatment significantly impacts the growth of HR+/Her2- breast cancer cell lines. Our results suggest that inhibiting DYRK1A-DCAF7 association is a potential route to increase DYRK1A activity and may be beneficial for breast cancers with dysregulated CDK4/6 activity.

## INTRODUCTION

DYRK1A (Dual-specificity tyrosine-regulated kinase 1A) is a dosage-sensitive serine/threonine kinase that acts as a multifunctional regulator of cell-cycle progression, cell fate decisions, and cellular homeostasis [1, 2]. DYRK1A has been implicated in a broad range of human diseases, most prominently Down syndrome, Alzheimer’s, and cancer [3–7]. DCAF7/HAN11/WDR68 (hereafter DCAF7) is a developmentally essential, WD40-repeat protein found to be associated with DYRK1A across proteomic and biochemical studies [8–11]. DCAF7 has emerged as a key regulator of DYRK1A, yet how their interaction shapes DYRK1A signaling, and thereby cell-fate and proliferation decisions, remains poorly understood.

The role of DYRK1A in disease has been largely related to its mechanistic role in promoting differentiation and cell-cycle exit during development [6, 12, 13]. Several mechanisms explain how DYRK1A negatively regulates cell-cycle progression, generally by acting upstream of the CDK–RB–E2F pathway that controls the G_1_–S restriction point. First, DYRK1A phosphorylation of Cyclin D1 (CycD1) at T286 promotes its nuclear export and proteasomal degradation [2, 5, 14]. The resulting shortened CycD1 half-life leads to lower CDK4/6 activity. Second, DYRK1A can increase levels of the CDK inhibitors p27 and p21. DYRK1A directly phosphorylates p27, leading to its increased stability, and p53, which induces p21 expression [15]. By both reducing CycD levels and increasing CDK inhibitor concentration, DYRK1A activity limits RB phosphorylation and suppresses E2F-dependent transcription required for S-phase entry. Lastly, DYRK1A has been shown to phosphorylate LIN52, promoting DREAM complex formation and transcriptional repression of cell-cycle genes [16, 17].

This ability of DYRK1A to influence the cell cycle has made it the focus of many oncology studies in recent years. While the above described roles as a negative regulator of the cell cycle suggest DYRK1A might be tumor suppressive, the literature supports context-dependent, often opposed roles for DYRK1A in cancer [4]. On the tumor-promoting side, DYRK1A is overexpressed and required for B-cell acute lymphoblastic leukemia (B-ALL). Pharmacologic inhibition of DYRK1A reduced B-ALL proliferation *in vitro* and *in vivo* [18]. Interestingly, this dependence on DYRK1A may explain some of the correlation between Down syndrome and predisposition to leukemia [19]. In pancreatic ductal adenocarcinoma (PDAC), DYRK1A was found to stabilize the receptor tyrosine kinase c-MET through SPRY2, thereby prolonging MAPK signaling. Reducing DYRK1A expression in PANC-1 cells reduced proliferation and *in vivo* tumorigenicity in xenografts [20]. Another recent pancreatic cancer study also linked DYRK1A activity to maintenance of oncogenic KRAS^G12D^/RAS-MAPK signaling [21]. An additional consideration is the fact that quiescence can be beneficial for some tumors. Although promoting cell-cycle exit is classically a growth-suppressive mechanism, dormant tumor cells can be highly resistant to chemotherapy. Recent evidence has shown that inhibiting DYRK1A can sensitize cancer cells to G_1_/S targeting chemotherapeutic agents [22]. Despite these studies, data from the Cancer Dependency Map (DepMap) does not suggest broad cancer dependency; DYRK1A is designated as a non-essential gene in ∼88% of cancer cell lines probed by CRISPR deletion.

The evidence for a tumor suppressive role of DYRK1A tends to be more circumstantial. In one study, Down syndrome patients had a 14-fold lower risk of dying from breast cancer [23]. Additionally, cases of Down syndrome were completely absent from a cohort of 6,724 children with neuroblastoma in a 1998 study [24]. Data from The Cancer Genome Atlas has identified high DYRK1A expression as a favorable prognostic marker in kidney renal clear cell carcinoma. Although correlative, these studies highlight context dependent cases where increased DYRK1A activity might be contributing to tissue dependent tumor suppression. An experimental study found lower DYRK1A expression in acute myeloid leukemia (AML) patient samples than in normal controls and even lower expression in relapsed or refractory disease [25]. Increasing DYRK1A expression caused accumulation of cells in G_0_/G_1_ and inhibited proliferation, in part by promoting c-MYC downregulation.

DCAF7 is a broadly conserved WD40-repeat protein. The WD40 repeat structural motif is a β-propeller fold that provides a versatile platform for protein–protein interactions and is commonly utilized in E3 ubiquitin ligase complexes as a substrate receptor subunit [26–28]. However, despite evidence that it forms a complex with AMBRA1, DDB1, and Cul4, the role of DCAF7 in E3 ligase activities is not well defined [29]. Similar to DYRK1A, DCAF7 has been shown to have an essential role in vertebrate embryonic development. In zebrafish, DCAF7 mutants exhibit severe craniofacial abnormalities and defects in endoderm formation [30]. Mice with a homozygous DCAF7 knockout exhibit intrauterine growth retardation and death during gestation [31].

One of the most well-established facets of DCAF7 is its propinquity to DYRK1A across multiple proteomic and biochemical studies. As early as 2004, the two proteins were shown to co-immunoprecipitate [32] and later it was shown that this interaction is highly dependent on the N-terminus of DYRK1A [33]. DCAF7 has also been implicated in tethering DYRK1A to the transcriptional machinery, leading to phosphorylation of RNA Pol II, and in stimulating lineage-specific gene expression; without DCAF7 this output is significantly diminished, leading to failure of differentiation programs [10]. In C2C12 mouse myoblasts and human HeLa cells lacking DCAF7, DYRK1A protein level is significantly reduced [9]. This decrease does not result from large reductions in DYRK1A mRNA nor is it fully rescued by proteasome inhibition, suggesting that DCAF7 may stabilize DYRK1A via facilitating correct folding, complex formation, or protection from non-canonical degradation pathways. Dysregulation of a DCAF7-DYRK1A-KIAA0232 complex has also been implicated in autism spectrum disorder (ASD) [34]. These results suggest that DCAF7 participates in differentiation and cell-cycle exit through interaction with DYRK1A. However, the functional relationship between DCAF7 and DYRK1A appears to be context dependent. Although a growth-suppressive role for the DYRK1A-DCAF7 complex appears plausible, it has been observed that RNAi depletion of DCAF7 significantly reduced growth of COS7 and KB cells [33]. DCAF7 is highly expressed in hepatocellular carcinoma (HCC) and its deletion both sensitizes cells to treatment and inhibits growth [35]. Furthermore, DCAF7 can attenuate GLI1 transcription, a process known to be regulated positively by DYRK1A [36, 37]. These seemingly conflicting observations prompted us to investigate how DCAF7 modulates DYRK1A activity to regulate cell-cycle progression.

## RESULTS

### DYRK1A binds DCAF7 through electrostatic interactions involving DYRK1A’s N-terminus

To better understand the interaction interface between DYRK1A and DCAF7, we used AlphaFold3 to model co-folding of the full-length protein complex (Fig. 1A-B, Fig. S1). In all generated models, AlphaFold3 predicted an interaction between the N-terminal alpha helix of DYRK1A and the center pocket of DCAF7 with high confidence. This structural model of the complex supports earlier work showing that the N-terminus of DYRK1A is necessary for the interaction [33]. We identified multiple residues from the predicted structure that could contribute to affinity between the proteins. Basic residues R94 and K95 on DYRK1A is found in close proximity to acidic residues E41 and D253 on DCAF7, and L93 of DYRK1A is positioned furthest into the binding pocket, potentially forming hydrophobic contacts with L224 or M239 on the DCAF7 side.

**Fig. 1.**
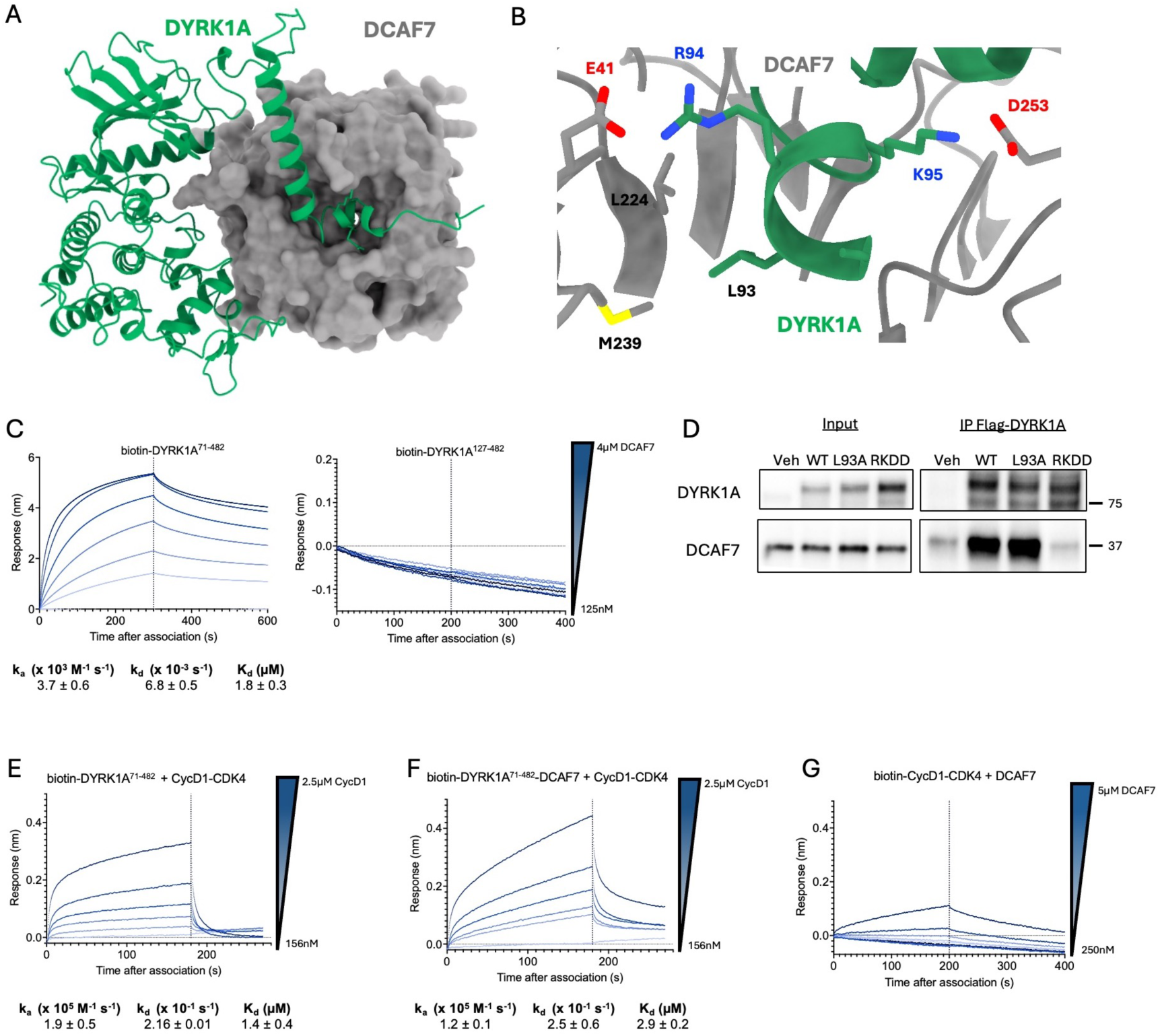
DYRK1A binds DCAF7 through electrostatic interactions. A-B. AlphaFold3-predicted interaction interface between DYRK1A (green) and DCAF7 (grey). **A** Overview of the predicted full-length DYRK1A–DCAF7 protein complex generated using AlphaFold3. **B** Magnified view of the predicted interaction interface, highlighting the N-terminal α-helix of DYRK1A within the central binding pocket of DCAF7. DYRK1A residues R94 and K95 are positioned near DCAF7 residues E41 and D253, respectively, while L93 extends into the binding pocket and may form hydrophobic contacts with DCAF7 residues L224 and M239. **C** Sensorgrams of DCAF7 binding to streptavidin BLI sensors pre-loaded with biotin-DYRK1A. Vertical dotted line denotes start of dissociation step. Each trace represents a different concentration of DCAF7. Average association (k_a_) and dissociation (k_d_) rate constants and the dissociation equilibrium constant K_d_ from the set of six sensorgrams are reported with standard deviation reported as error. **D** Co-immunoprecipitation of overexpressed Flag-DYRK1A and endogenous DCAF7 from HCT116 cells. **E** CycD1-CDK4 binding to streptavidin BLI sensors pre-loaded with biotin-DYRK1A. **F** CycD1-CDK4 binding to BLI sensors pre-loaded with biotin-DYRK1A-DCAF7 complex. **G** DCAF7 binding to streptavidin BLI sensors pre-loaded with biotin-CycD1-CDK4.

To study the interaction of DYRK1A and DCAF7 *in vitro,* we recombinantly expressed full-length DCAF7 and two forms of DYRK1A. One construct of DYRK1A (residues 127-482) was limited to the structured catalytic core of the protein. The other construct (71-482) included part of the N-terminal tail that associates with DCAF7 in the structural models. Binding affinities were measured by biolayer interferometry (BLI) using biotinylated DYRK1A variants immobilized on streptavidin sensors, followed by incubation with DCAF7. Binding to DYRK1A^71-482^ was observed with an affinity of K_d_ =1.8 ± 0.3 µM (Fig. 1C). Interaction of the shorter construct DYRK1A^127-482^ with DCAF7 could not be detected using BLI. To further investigate specific residues involved in binding, we overexpressed wild type (WT) and mutated versions of FLAG-tagged DYRK1A in HCT116 cells and co-immunoprecipitated endogenous DCAF7 (Fig. 1D). Wild-type DYRK1A was able to efficiently co-immunoprecipitate (co-IP) DCAF7; however, reversing the charge of basic residues on the tail reduced co-IP signal to background levels. The L93A mutation was not sufficient to disrupt binding in this assay. Nevertheless, the result from mutation of the charged residues supports the binding mode predicted by Alphafold3 and demonstrates the importance of electrostatic contacts between the two proteins.

### DCAF7 does not influence DYRK1A’s recruitment of cell-cycle regulators

Considering it has been shown that DCAF7 facilitates substrate recruitment to DYRK1A [11, 38], we tested whether DCAF7 binds any canonical cell-cycle regulators. Using BLI, we first measured affinity of DYRK1A^71-482^ towards CycD1, p27, and LIN52 (Fig. 1E & S2A). We measured a modest affinity of K_d_ = 1.4 ± 0.4 µM for CycD1 in complex with CDK4 (Fig. 1E); these experiments were performed with the complex, because recombinant CycD1 could only be purified when co-expressed with CDK4. In contrast, we only detected nonspecific signals when assaying LIN52 and p27 (Fig. S2A). Next, we loaded DYRK1A^71-482^ pre-incubated with DCAF7, keeping the concentration of DCAF7 consistent throughout the buffers (Fig. 1F & S2B). The affinity of CycD1-CDK4 to DYRK1A was similar in the presence of DCAF7, and signals from p27 and LIN52 remained unaltered. These results suggest that for these proteins, DCAF7 is not facilitating tighter or weaker complex formation. It also appears DYRK1A has different modes of interacting with individual substrates. CycD1-CDK4 forms a more stable complex, while p27 and LIN52 likely interact more transiently, as seen in other kinase substrates [39]. We also tested whether DCAF7 showed any affinity towards DYRK1A substrates. Testing DCAF7 binding to biotinylated substrates, we found no appreciable affinity towards CycD1, p27, or LIN52 (Fig. 1G & S2C). These observations suggest that DCAF7 does not play a role in recruiting cell-cycle regulators to DYRK1A.

### DCAF7 modulates DYRK1A kinase activity

Although binding of DCAF7 to DYRK1A did not change substrate interactions assayed by BLI, we hypothesized that DYRK1A catalytic activity might still be altered. We used ^32^P-labeled ATP incorporation to measure the kinase activity of DYRK1A in the presence or absence of DCAF7. We found that increasing amounts of DCAF7 inhibited DYRK1A’s ability to phosphorylate CycD1 (Fig. 2A). There only appeared to be an effect of DCAF7 on LIN52 phosphorylation at the highest concentration of 10 µM. Phosphorylation of p27 seemed to increase with small amounts of DCAF7 but decreased with high amounts of DCAF7 (Fig. 2A). With the benefit of antibodies targeted towards sites of interest on CycD1 and p27, we also probed samples for changes in phosphorylation by western blot and directly compared to radiolabeled substrate (Fig 2B). Phosphorylation of T286 on CycD1 demonstrated strong response to DCAF7 comparable to total phosphorylation. Conversely, p27 S10 phosphorylation appeared different from bulk phosphorylation, with S10 signal reduced at low levels of DCAF7 similar to T286 on Cyclin D1 (Fig. 2B). This observation suggests that DCAF7 has the potential to modulate DYRK1A activity differently at different phosphorylation sites, even within the same substrate.

**Fig. 2.**
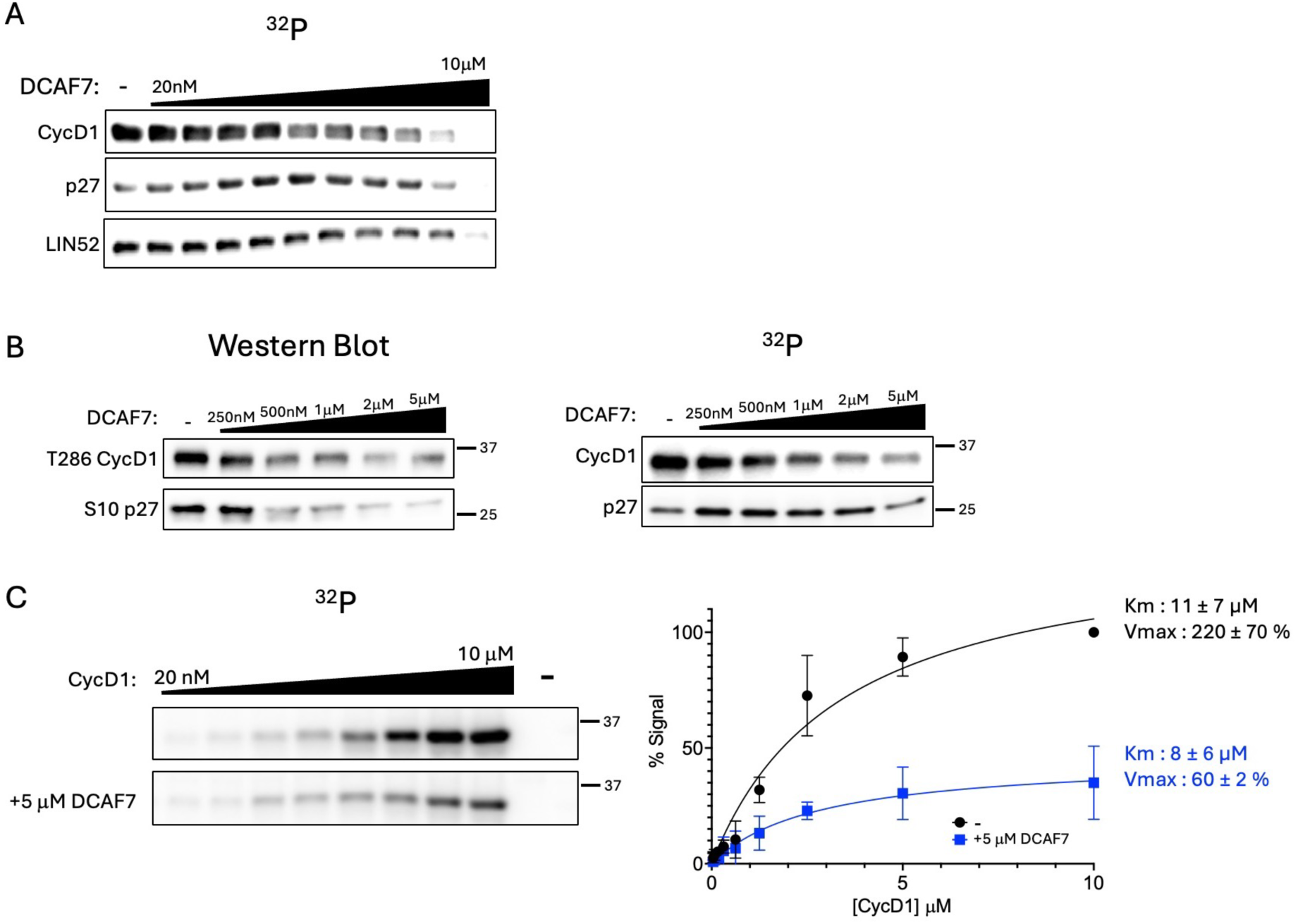
DCAF7 modulates DYRK1A kinase activity. **A** Kinase assays measuring effects of DCAF7 concentration on incorporation of [^32^P] ATP on the indicated substrates. In these experiments, 2 μM substrate was mixed with 200 nM DYRK1A^71-482^. The CycD1 substrate was added to the reaction as a complex with CDK4. **B** Phosphorylation of CycD1 and p27 quantified by western blot with phospho-specific antibodies or [^32^P] incorporation. **C** Measuring effects of 5 μM DCAF7 on initial reaction rate over a range of substrate (CycD1-CDK4). Phosphor screen signals quantified and graphed on the right. The signal is normalized to 100% using the intensity of the band at the highest concentration in the experiment without DCAF7(top). The - lane at the right lacks CycD1 substrate.

We explored the inhibitory effect of DCAF7 on CycD1 phosphorylation further by performing steady state kinetic analysis in the presence and absence of saturating amounts of DCAF7. When titrating CycD1 substrate, we observed a higher maximum signal, corresponding to a faster maximum rate, in the absence of DCAF7; however, we measured a similar K_M_ for CycD1 without and with DCAF7 (Fig. 2C). This result suggests that DCAF7 is not a competitive inhibitor for substrate and likely alters the catalytic step of the phosphotransfer reaction in some way other than influencing substrate binding. In summary, we have demonstrated a negative effect of DCAF7 on DYRK1A kinase activity *in vitro*.

### DCAF7 promotes the G_1_ to S-phase transition

DCAF7 amplifications have been observed in several different cancer types and most commonly in breast cancer, with a high of ∼8% of breast invasive carcinomas having amplified DCAF7 based on data curated in cBioPortal (Fig. 3A) [40]. This analysis suggests DCAF7 may contribute to proliferation in certain contexts. We examined how modulating DCAF7 levels might influence cell-cycle progression. We first overexpressed DCAF7 in HCT116 cells and analyzed cell-cycle distribution by flow cytometry. We observed a significant reduction in the G_1_ population and an increase of cells in S and G2/M phase (Fig. 3B). Western blot analysis of HCT116 whole cell extracts revealed that overexpression of DCAF7 resulted in lower levels of CycD1 and p27, whereas DYRK1A levels did not change (Fig. 3C). We hypothesize that these differences are due to a smaller G_1_ population of cells, which express greater levels of CycD1 and p27. We next tested whether cell-cycle distribution is modulated by DCAF7 depletion. Across three cell lines, G_1_ levels increased 10-15% upon DCAF7 depletion via siRNA (Fig 3D and Fig. S3A). We also tested an independent targeting sequence in HCT116 cells, which behaved similarly (Fig. S3B). After observing these effects on the cell cycle, we wanted to analyze if DCAF7 is expressed in a cell-cycle dependent manner. We arrested HCT116 cells with a thymidine block and release (Fig. S3C-S3D). No obvious changes to DCAF7 protein levels were observed across different cell-cycle phases.

**Fig. 3.**
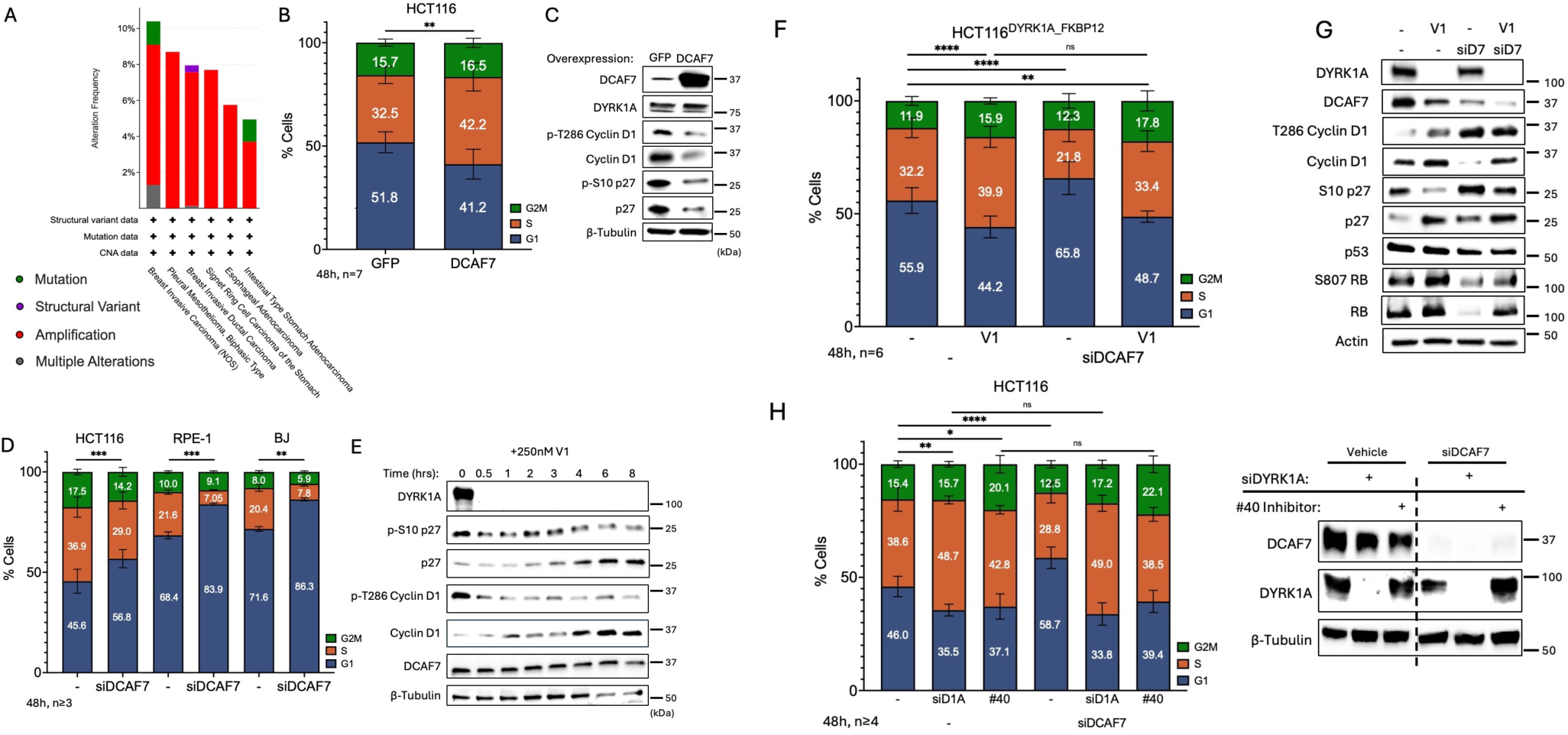
DCAF7 promotes the G1 to S-phase Transition. **A** Data from cBioportal detailing cancer types with the most frequent DCAF7 genetic alterations. **B** Cell cycle analysis of HCT116 cells with overexpressed DCAF7. ** indicates p<0.01 (see methods for description of statistical analyses). **C** Western blot analysis of HCT116 cells with overexpressed DCAF7. **D** Cell cycle analysis of HCT116, RPE-1, and BJ cells treated with siRNA targeting DCAF7. ** p < 0.01, *** p < 0.001. **E** Western blot analysis of time course of HCT116^DYRK1A_FKBP12^ cells dosed with 250 nM dTag-V1 (V1). **F-G** Cell cycle analysis and western blots of HCT116_DYRK1A^FKBP12^ +/- V1 degrader and siDCAF7. **H** Cell cycle analysis and western blots of HCT116 cells dosed with siDCAF7, siDYRK1A, and/or DYRK1A inhibitor (#40). ** p < 0.01, **** p < 0.0001

We next investigated whether the cell-cycle effects of modulating DCAF7 levels were dependent on DYRK1A activity. To better understand the effects of acute loss of DYRK1A activity (0-8 h) in cultured cells, we tagged DYRK1A with FKBP12^F36V^ at its endogenous locus in HCT116 cells (HCT116^DYRK1A_FKBP12^). FKBP12^F36V^ allows rapid recruitment of VHL and efficient protein degradation upon addition of the bifunctional degrader dTAGV-1 (V1) [41]. Importantly, HCT116 cells do not express DYRK1B, making them a good model to isolate the effects of DYRK1A on cell-cycle progression (Fig. S3E) [42]. Upon addition of 250 nM V1, DYRK1A was degraded below detection levels by 30 min (Fig. 3E). Already 30 min after inducing depletion of DYRK1A, phosphorylation of CycD1 at T286 was drastically reduced. Following 8h of DYRK1A depletion, CycD1 levels increased, which is consistent with the observation that T286 phosphorylation promotes degradation. Phosphorylation of p27 at S10 was also reduced in all DYRK1A-depleted samples. However, even though this phosphorylation has been described as stabilizing p27 [14], in this context, p27 levels were elevated at 2-8h after inducing DYRK1A degradation. As previously noted, S10 phosphorylation may be critical for the G_0_-G_1_ transition, but may not affect p27 stability later in the cell cycle [43]. Potentially, changes in phosphorylation of additional p27 residues supports accumulation of p27. In contrast to CycD1 and p27, DCAF7 levels remained largely unchanged upon acute DYRK1A depletion. We also tagged DCAF7 with FKBP12 and were able to isolate both hetero- and homozygous tagged clones. However, immunoprecipitation experiments revealed addition of the FKBP12 at the C-terminus prevented DCAF7 from interacting with DYRK1A (Fig S3F), and so we did not analyze these cells further.

Next, we determined if the effects of DCAF7 depletion could be rescued by loss of DYRK1A activity. We collected HCT116^DYRK1A_FKBP12^ cells after 48h treatment with V1 (Fig. 3F). Addition of V1 alone resulted in a ∼12% reduction in G_1_ cells, which is consistent with chemical inhibition of DYRK1A (Fig. S3G). Similarly to short term depletion (Fig. 3E), CycD1 and p27 levels were increased, and p27 phosphorylation was decreased 48h after DYRK1A degradation (Fig. 3G). CycD1 phosphorylation was slightly elevated compared to control, likely as a consequence of increasing total protein levels. Additionally, RB phosphorylation was elevated, consistent with accumulation of cells in S and G2/M phases. DCAF7 levels were also somewhat reduced, possibly due to on-target ubiquitination by VHL of DYRK1A^FKBP12^-DCAF7 complexes.

In parallel, DCAF7 was depleted siRNA, which increased the G_1_ population by approximately 10% (Fig. 3F). In western blot analysis, CycD1 and p27 phosphorylation increased, levels of total CycD1 decreased, and levels of p27 increased compared to control cells (Fig. 3G). Consistent with G_1_ arrest, RB phosphorylation and total levels were diminished. When both treatments were applied in tandem, the effects of DCAF7 knockdown were largely rescued. Cell-cycle distribution was not significantly changed from V1 treatment alone. CycD1 and p27 returned to levels similar to V1 treatment, although phosphorylation was still elevated in both cases. From these results, we conclude that the phenotype associated with DCAF7 depletion is largely mediated through DYRK1A. We also tested two orthogonal means of reducing DYRK1A activity in combination with

DCAF7 depletion (Fig. 3H). For chemical inhibition, we used the potent and selective DYRK1A inhibitor (compound #40), which contains an imidazo-[4,5-b]-pyridine core [44]. Chemical inhibition and siRNA-mediated knock-down of DYRK1A produced similar effects in HCT116^WT^ cells to V1 addition in HCT116^DYRK1A_FKBP12^ cells. DCAF7 depletion produced a similar G_1_ accumulation, which could be rescued by reduction of DYRK1A activity.

In summary, these data point to a pro-proliferative role of DCAF7 and opposing roles for DYRK1A and DCAF7 in cell-cycle control. Consistent with our biochemical data, knockdown of DCAF7 leads to increased phosphorylation of CycD1 and p27 and subsequent changes to cell-cycle progression consistent with increased DYRK1A activity. These effects can be rescued by multiple independent means of inhibiting DYRK1A.

### DCAF7 knockdown sensitivity correlates with CycD1-CDK4/6 dependency

In the Cancer Dependency Map (DepMap), DCAF7 is listed as a common essential gene with 47% of cancers tested showing dependency upon CRISPR deletion [45]. Of particular interest to us was the fact that CDK6 was ranked in the top ten among co-dependent genes (Fig. 4A). Based on this analysis and our finding connecting DCAF7-DYRK1A to CycD1, we reasoned that HR+/Her2- breast cancer would be a strong candidate for sensitivity to DCAF7 depletion. HR+/Her2- cancer hallmarks include CycD1 amplification and elevated CDK4/6 activity, and they are sensitive to CDK4/6 inhibitors.

**Fig. 4.**
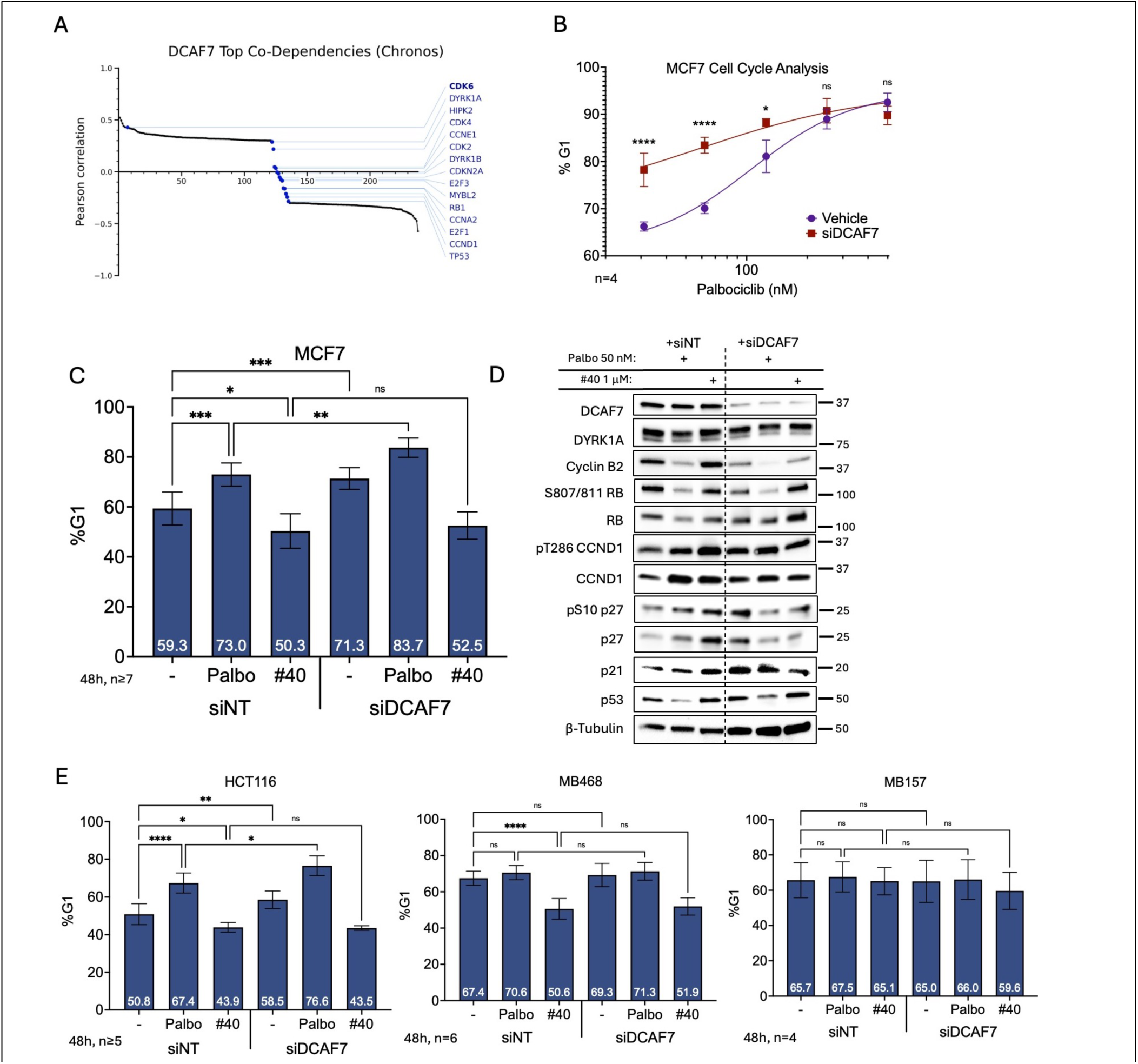
DCAF7 knockdown sensitivity correlates with CycD1-CDK4/6 dependency. **A** Analysis of DCAF7 co-dependency scores with cell cycle genes. **B** Cell cycle analysis of palbociclib dose response in MCF7 Cells +/- DCAF7 knockdown. ns not significant, * p<0.05, **** p<0.0001 **C-D** Cell cycle analysis and western blots of MCF7 cells dosed with siDCAF7, 50nM palbociclib, and/or 1µM DYRK1A inhibitor (#40).**** p < 0.0001 **E** Cell cycle analysis of multiple cell lines dosed with siDCAF7, 1 µM palbociclib, and/or 1 µM DYRK1A inhibitor (#40). ns not significant, * p<0.05, ** p < 0.01, **** p<0.0001

To test this hypothesis, we dosed MCF7 cells with palbociclib in combination with DCAF7 knockdown (Fig. S4). This cell model is sensitive to palbociclib, which arrests cells in G_1_ (IC50 ∼100nM) (Fig. 4B) [46]. When DCAF7 was knocked down in addition to palbociclib treatment, the IC50 was similar but the G_1_ population was raised significantly at intermediate doses of palbociclib. We intentionally used 50 nM to dose palbociclib below saturating concentrations in combination with siDCAF7 and/or the DYRK1A inhibitor compound #40 for additional cell-cycle (Fig. 4C) and western blot (Fig. 4D) analysis. We observed a 12% increase in G_1_ cells at 50 nM palbociclib and a 10% increase with siDCAF7 compared to control cells. When combining palbociclib and siDCAF7, MCF7 cells displayed an even stronger G_1_ accumulation. Additionally, Cyclin D1 T286 phosphorylation increased, and both p27 and p21 were stabilized in response to DCAF7 KD (Fig. 4D). Cyclin B2 levels were lower, and RB was dephosphorylated with palbociclib or siDCAF7 treatment, consistent with G_1_ arrest of these cells. Additionally, these effects could be rescued with DYRK1A inhibition. Although not a breast cancer cell line, HCT116 cells have inactive p16 and functional RB, making them a good orthogonal, palbociclib-sensitive model. Although a higher dose of palbociclib was needed (Fig.4E), we observed similar, additive effects of the CDK4/6 inhibitor with DCAF7 knockdown and rescue with DYRK1A inhibitor.

Next, we tested the effects of DCAF7 knockdown in combination with palbociclib in the triple negative breast cancer lines MDA-MB-468 (MB468) and MDA-MB-157 (MB157) (Fig. 4E and Fig. S4). CDK4/6 activity is dispensable for growth of these cells [46, 47], either because of loss of functional RB (MB468) or amplification of Cyclin E1 (CycE1) (MB157). Similar to as previously described [46], we observed little to no response of these cells to treatment with palbociclib at concentrations as high as 2 µM. We observed no cell-cycle effects in response to DCAF7 knockdown or both treatments in combination. Additionally, MB157 cells did not respond to DYRK1A inhibition, further highlighting the importance of both CDK4/6 and DYRK1A activity for DCAF7 to influence the cell cycle. In these experiments, sensitivity to DCAF7 knockdown appears to correlate strongly with sensitivity to palbociclib. These results suggest that DCAF7 influence on the cell cycle is related to its impact on CDK4/6-CycD1 activity through DYRK1A.

We investigated how these cell-cycle effects translate to growth rates over longer treatment periods of 4-5 days. Consistent with our observed cell-cycle effects, palbociclib treatment and DCAF7 knockdown reduced growth rates significantly in T47D and MCF7 cells, and combination treatment had a strong additive effect (Fig. 5A). To gain further mechanistic insight, we analyzed the growth of T47D cells overexpressing proteins implicated in resistance to CDK4/6 inhibitors (Fig. 5B). Expectedly, CycE1, CycD1-CDK4, and CDK6 overexpression each attenuated the growth-inhibitory effect of palbociclib. CDK2, which is the primary CDK activated by CycE, is poorly inhibited by palbociclib. CycD1-CDK4, and CDK6 overexpression attenuate dosed concentrations of palbociclib by simply elevating the amount of free kinase in cells. In contrast to our observations using palbociclib, only CDK6 overexpression was able to significantly alter the effects of DCAF7 knockdown. This observation suggests the effect of DCAF7 KD is not solely through CycD1 stability, as increased kinase expression without CycD1 overexpression is sufficient to partially rescue growth. One possibility is that increased p27 and p21 stability, mediated through DCAF7 knockdown, also contribute to limiting G_1_ CDK activity. This result also implies CDK4 and CDK6 are not functionally equivalent in this context. Several studies have demonstrated unique effects of CDK6 in acquired resistance [48–51]. Co-treatment of siDCAF7 and palbociclib, however (Fig. 5C), still proved an effective means of inhibiting growth over the course of 120 h. This result suggests combined inhibition of DCAF7 and CDK4/6 may be an effective strategy to limit growth in cells with acquired CDK4/6i resistance.

**Figure 5.**
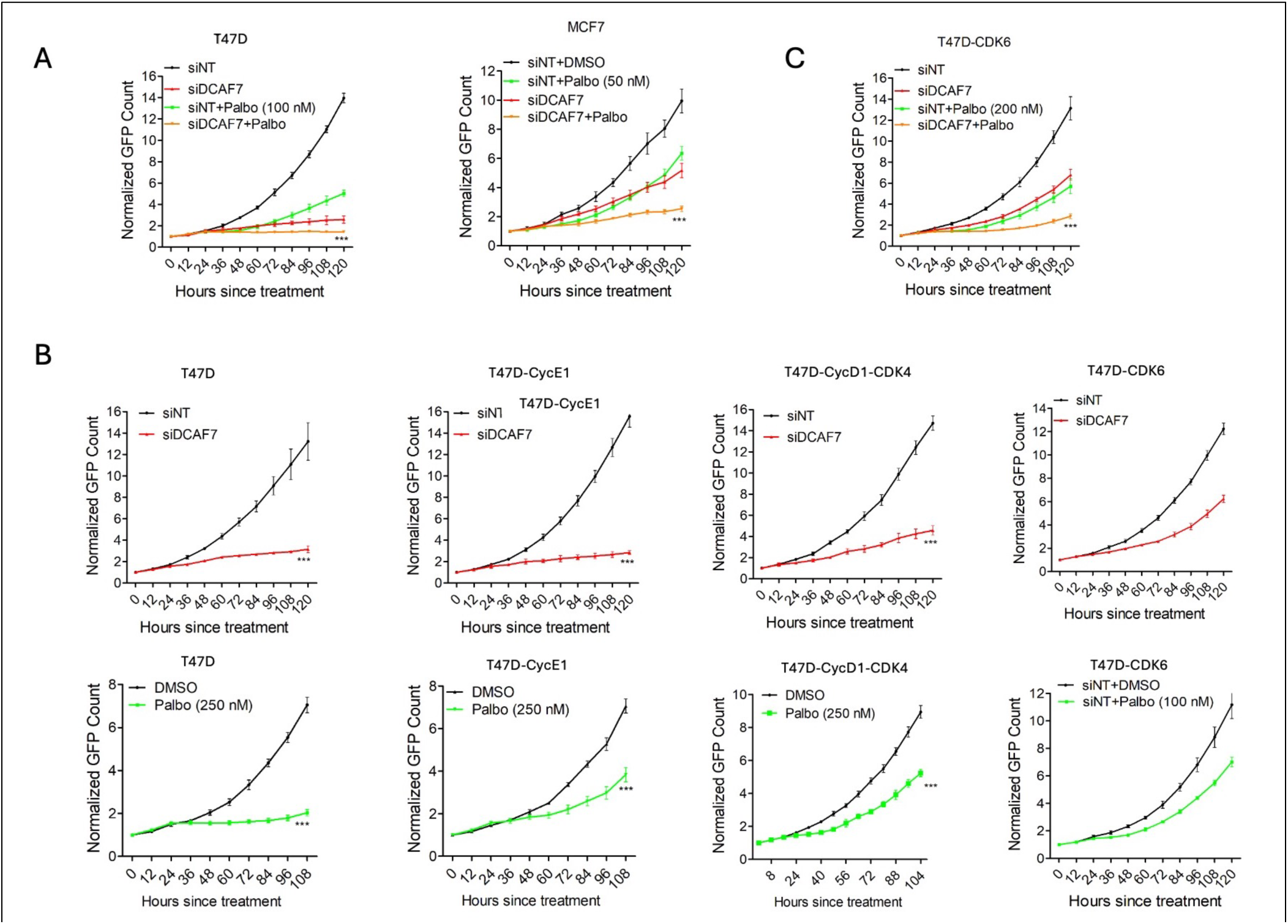
DCAF7 knockdown limits growth of HR+/HER2- breast cancers. Cell growth in T47D or MCF7 cells monitored over 108-120h under the indicated experimental conditions. The protein names in each graph title indicates that it is constitutively over expressed in that line. Nuclear GFP fluorescence was used to normalize growth measurements to untreated controls. The *** Indicates that the set of data points are distinct with p<0.001, as determined by a 2-way Anova test.

## DISCUSSION

DCAF7 has been identified repeatedly as a binding partner of DYRK1A, but its specific role in regulating DYRK1A activity remains poorly understood. Here, we demonstrate that DCAF7 modulates DYRK1A activity and identify a novel function for this interaction in cell-cycle control. We demonstrate that DYRK1A and DCAF7 bind *in vitro* with a moderate affinity by BLI and a sequence towards the N-terminus of DYRK1A is necessary for this interaction (Fig. 1C). We also show for the first time, DCAF7 inhibits phosphorylation of CycD1 and changes how DYRK1A phosphorylates p27. In the latter case, it seems DCAF7 is directing kinase activity away from S10 and towards other residues. Although we could not detect strong direct interactions between DCAF7 and any of the substrates (Fig. 1G, S2C), DCAF7 may change available substrate docking sites within the context of DCAF7-DYRK1A-substrate trimer complexes and thereby modulate accessibility of different phosphorylation sites. A somewhat similar phenomenon has been observed with ERK activity, for which two distinct docking sites can direct activity towards multiple potential sites of phosphorylation [52]. We propose that DCAF7 similarly impacts the ability of DYRK1A to access specific residues for catalysis.

Manipulating DCAF7 expression levels across several cell types alters progression into S-phase, and this effect is dependent on DYRK1A activity (Fig. 3B-G). Generally, the cells we tested appeared resistant to loss of DCAF7, as siRNAs tested showed relatively low knockdown efficiency. An alternative approach would be to permanently knockout DCAF7. Although our data support a model in which DCAF7 antagonizes DYRK1A activity, it has been shown in knockout models that DCAF7 is critical to stability of DYRK1A [9]. Whether this result is a direct effect of protein stability or a downstream compensation through gene regulation is an open question. Critically, time seems to play an important factor in whether DYRK1A stability is impacted by DCAF7 loss. In our transient DCAF7 knockdown experiments, DYRK1A levels only show modest if any changes after 48h (Fig. 3G, 3H, 4D). Cells may have a strong selection pressure to lose DYRK1A when DCAF7 is permanently depleted, consistent with DYRK1A’s function as a cell-cycle inhibitor. Unfortunately, this effect makes it difficult to interpret DCAF7 function from CRISPR knockouts, because DYRK1A is also lost with DCAF7.

Using the dTAG system, we achieved rapid and highly efficient depletion of DYRK1A. From these experiments we find CycD1 and p27 phosphorylation to be useful, direct readouts of DYRK1A activity (Fig. 3E). One interesting finding from the generation of degradable DYRK1A cells is S10 p27 phosphorylation does not always correlate with stability. One theory could be that p27 stabilization is a compensatory mechanism for DYRK1A loss, although the kinetics and timing mirror the stabilization we see on CycD1. It is possible that other phosphorylation events also affect p27 stability. As seen in our kinase assays, signal from the S10 antibody does not capture the full extent of phosphorylation. When dosed alone however, siDCAF7 did produce both higher levels of p27 S10 phosphorylation and total protein stabilization compared to control cells (Fig. 3G & 4D). We can also not rule out the possibility that V1 may have some off-target effects leading to cellular stress response pathway activation and upregulation of p27.

The fact that DCAF7 expression does not appear to change during the cell cycle or between cell-cycle exit and entry is curious given its proposed role as a regulator, and it raises the question of how DCAF7 inhibition of DYRK1A is controlled. As yet undiscovered PTMs on DYRK1A or DCAF7 regulating affinity may be the most likely solution. Subtle changes in expression in different tissues during development also seems highly likely. In our models, where cells are cycling and more or less in homeostasis, DCAF7 regulating consistently low level of DYRK1A activity may be beneficial to slow progression just enough to complete the necessary preparations for S-phase entry. In this case, cell decisions to enter the cell cycle and commit to S-phase are probably more strongly tied to other factors, and DYRK1A does not need an all or nothing ‘off switch’. We might expect this to be different during neurodevelopment, when DYRK1A and DCAF7 have more critical roles [8, 31].

We find that DCAF7 knockdown is effective at limiting growth of two HR+/Her2- breast cancer models and that its suppressive activity correlates with sensitivity of cell models to CDK4/6 inhibition (Fig. 4, 5). When a moderate dose of palbociclib is applied in tandem, accumulation of cells in G_1_ and growth inhibition is greater than either treatment alone. The fact that the triple negative lines tested are insensitive to both treatments strongly suggests Cyclin D1-CDK4/6 activity is responsible for the effects of knocking down DCAF7. Interestingly, Cyclin D1-CDK4 overexpression does not confer total resistance to DCAF7 knockdown as much as CDK6 alone. This observation suggests different roles for CDK4 and CDK6. Why this effect was not observed with CDK4 overexpression requires further study, but the result reflects evidence that CDK6 uniquely confers resistance to chemotherapeutic agents and may have kinase independent functions [48–51]. This observation is also consistent with the high DepMap co-dependency score between DCAF7 and CDK6, whereas CDK4 shows no such association.

In summary, we identified a novel role for DCAF7 in modulation of the cell cycle. The data presented here in cancer cell models and analysis indicating that DCAF7 is found amplified in several cancers implicate DCAF7 as a potential tumor promoter. The interaction between DCAF7 and DYRK1A appears to be mediated through a small interface that presents a novel druggable pocket. Based on Alphafold3 modeling and our validation, this interface has the potential to be inhibited by small molecules or alpha helix mimetics. Experiments presented here suggest inhibiting DCAF7 association may be a mechanism to increase DYRK1A activity, slow growth of HR+/Her2- breast cancer cells, and reinforce CDK4/6 inhibitors.

## METHODS

### Recombinant protein expression and purification

Unless otherwise stated, GST fused protein constructs were expressed in Escherichia coli BL21 (DE3) cells from a pGEX plasmid. Transformed BL21 cells were cultured in LB medium supplemented with 100 μg/mL ampicillin. Protein expression was induced at an OD₆₀₀ of 0.8 using 1 mM IPTG. The cultures were grown overnight at 20 °C. The cells were harvested by centrifugation and resuspended in lysis buffer containing 50 mM Tris-HCl pH 8.0, 150 mM NaCl, 1 mM TCEP, 1mM PMSF, and Sigma Protease Inhibitor cocktail P8340 according to manufacture recommendation. The cells were lysed by cell homogenization and clarified by centrifugation. The lysate was applied to a glutathione sepharose resin pre-equilibrated with buffer (50 mM Tris-HCl pH 8.0, 150 mM NaCl, 1 mM TCEP), and the protein was eluted using the same buffer but containing 20 mM reduced glutathione. The GST tag was cleaved by incubating the eluted protein with 0.1 mg/mL GST-TEV protease overnight at 4 °C. Following cleavage, the protein mixture was passed through a glutathione sepharose column to remove GST-TEV and free GST. The protein was subjected to size exclusion chromatography on a Superdex 75 column equilibrated with buffer containing 50 mM Tris-HCl pH 8.0, 500 mM NaCl, and 1 mM TCEP. Fractions containing the target protein were pooled and concentrated using centrifugal filtration. The purity of the final protein preparation was confirmed by SDS-PAGE, and protein was stored at –80 °C in 10% glycerol.

Full length DCAF7 was expressed as a histidine-tag fusion protein via baculoviral infection in Spodoptera frugiperda (SF9) insect cells using the pFastBac system. The cells were harvested by centrifugation and resuspended in lysis buffer containing 50 mM Tris-HCl pH 8.0, 300 mM NaCl, and 1 mM TCEP, 10mM β-mercaptoethanol, 1mM PMSF, and Sigma Protease Inhibitor cocktail P8340 according to manufacture recommendation. The cells were lysed by cell homogenizer and sonication and clarified by centrifugation. The lysate was applied to a nickel-nitrilotriacetic acid (Ni-NTA) column pre-equilibrated with lysis buffer supplemented with 10 mM imidazole. The resin with bound protein was washed with equilibration buffer containing 30 mM imidazole and subsequently bound proteins were eluted with buffer containing 200 mM imidazole. The protein was subjected to size exclusion chromatography on a Superdex 75 column equilibrated with buffer containing 50 mM Tris-HCl pH 8.0, 500 mM NaCl, and 1 mM TCEP, 10mM β-mercaptoethanol. Fractions containing the target protein were pooled and concentrated using centrifugal filtration. The purity of the final protein preparation was confirmed by SDS-PAGE, and protein was stored at –80 °C in 10% glycerol.

To obtain biotinylated proteins, we used sortase labeling as described (Theile et al., 2013), utilizing the N-terminal glycine that is left following TEV cleavage [53]. 50 µM DYRK1A was reacted with 500 µM of a synthetic biotin-LPETGG peptide and a final concentration of 50 µM purified His-tagged sortase in a final reaction volume of 1mL. The reaction was incubated overnight at 4 °C. Following the reaction, protein was purified again by passing over Ni-NTA and Superdex 75 columns and was stored as above. The Cyclin D1 used in the recombinant protein kinase assay is a complex of CDK4-CycD1 purified as previously described [54].

### Biolayer interferometry

BLI experiments were performed using an eight-channel Octet-RED96e (Sartorius). Experiments were performed in an assay buffer containing 25 mM Tris pH 8.0, 150 mM NaCl, 1 mM DTT, 2 mg/mL BSA, and 0.2% (v/v) Tween. Samples were formatted in a 96-well plate with each well containing 200 µL. For each experiment, we used eight streptavidin biosensor tips (Sartorius) that were loaded with biotinylated protein. All experiments were accompanied by reference measurements using unloaded streptavidin tips dipped into the same analyte-containing wells. Experiments in which analyte concentration was varied also contained a zero-analyte reference. Data were processed and fit using Octet software version 7 (Sartorius). Before fitting, all datasets were double reference-subtracted, aligned on the *y* axis through their respective baselines, aligned for interstep correction through their respective dissociation steps, and smoothened using Savitzky–Golay filtering. The association and dissociation were fit separately with a 1:1 binding model. The association and dissociation rate constants and the dissociation equilibrium constant were averaged across the set of sensorgrams with standard deviation reported as error.

### Kinase assays

Protein samples were mixed in a buffer containing 25 mM Tris-HCl pH 8.0, 150 mM NaCl, 20 mM MgCl₂, 1 mM DTT, and 200nM DYRK1A^71-482^. A mixture of non-radioactive and [γ- ^32^P]-ATP (∼10 µCi per reaction) was added to the assay samples at a final concentration of 200 nM and allowed to react for 15 min before quenching with addition of Laemmli buffer. For steady state experiments, CycD1-CDK4 was added to a master mix which was serially diluted 1:2 to obtain different concentrations. Following electrophoresis, the gel was dried and exposed overnight to a phosphor screen to capture the signal from the radiolabeled substrate protein. The phosphor screen was scanned using a GE Typhoon Trio Imager. Data were quantified using ImageQuant TL.

### Cell lines and cell culture

Unless otherwise stated, cells were grown in Dulbecco’s Modified Eagle Medium (DMEM), high glucose, and GlutaMAX [Gibco] supplemented with 10% FBS. MDA-MB-157 cells were grown in Gibco McCoy’s 5A (Modified) Medium [Gibco] supplemented with 10% FBS. MDA-MB-486 cells were grown in Gibco RPMI 1640 Medium [Gibco] supplemented with 10% FBS.

### Cell-Cycle Analysis by Flow Cytometry

Cells were harvested and fixed in ice-cold 70% ethanol prior to DNA staining. Fixed cells were stained with FxCycle™ Violet DNA stain in the presence of RNase to enable DNA content analysis by flow cytometry. Samples were analyzed using a BD CytoFLEX flow cytometer.

Flow cytometry data were analyzed using FlowJo software. Cells were initially gated based on forward- and side-scatter characteristics to exclude debris and identify the cell population of interest. Doublets and cell aggregates were excluded by discriminating singlets based on DNA fluorescence height versus width. DNA content histograms were generated from the gated singlet population, and cell-cycle distributions were determined using the automated univariate Watson pragmatic model in FlowJo.

### siRNA and plasmid transfections

Cells were reverse-transfected with small interfering RNA (siRNA) using Lipofectamine RNAiMAX Transfection Reagent (Thermo Fisher Scientific) according to the manufacturer’s instructions. Briefly, siRNA and RNAiMAX were separately diluted in DMEM 0% FBS Medium and subsequently combined and incubated at room temperature to allow formation of siRNA–lipid complexes. The resulting complexes were added to tissue-culture-treated plates containing cells in antibiotic-free growth medium at the desired seeding density. Cells were incubated under standard culture conditions (37 °C, 5% CO₂) and maintained in complete growth medium thereafter. Cells were transfected with 20 nM siRNA, or a non-targeting control siRNA. DYRK1A was targeted with siGENOME SMARTpooled siRNAs (Horizon – Dharmacon). Unless otherwise noted, DCAF7 was targeted with custom synthesized siRNA (siRNA #1) with the sequence 5’-GGAGAGAUCAACAAUGUGCAG-3’. SiGENOME individual siRNA D-019999-04 (siRNA #2) with the sequence 5’-GGACAGUCUACGCGAUGAA-3’ was used where noted.

Cells were collected or analyzed 48h after transfection for subsequent analyses. All siRNA transfections were performed using the same siRNA concentration and RNAiMAX-to-siRNA ratio across experimental conditions. Independent biological replicates were performed as indicated in the corresponding figure legends. Knockdown efficiency was validated via western blot.

### Electrophoresis & immunoblotting

Cells were washed with PBS and lysed in ice-cold RIPA lysis buffer supplemented with protease and phosphatase inhibitor cocktails. Lysates were clarified by centrifugation at 12,000 × g for 10 min at 4 °C. The supernatants were collected, and protein concentrations were determined using a bicinchoninic acid (BCA) protein assay according to the manufacturer’s instructions. Equal amounts of total protein were mixed with 4X Laemmli sample buffer containing β-mecaptoethanol and denatured at 95°C for 3 min. Samples were resolved by SDS-PAGE using 4–20% gradient polyacrylamide gels in tris-glycine-SDS running buffer. Electrophoresis was performed at 200V until adequate separation of the molecular-weight range of interest was achieved. Following electrophoresis, proteins were transferred to PVDF membranes using a BioRad Transblot Turbo according to the manufacturer’s recommendations. Membranes were briefly washed with TBS containing 0.1% Tween-20 (TBST) and blocked for 15 min at room temperature in 5% nonfat dry milk in TBST. Membranes were then incubated overnight at 4 °C with primary antibodies diluted in blocking buffer. Following 15 min wash with TBST, membranes were incubated with the appropriate horseradish peroxidase (HRP)-conjugated secondary antibody for 1 h at room temperature. Membranes were subsequently washed for 30-45min with TBST and developed using an enhanced chemiluminescence (ECL) substrate. Chemiluminescent signals were detected using a Biorad ChemiDoc imager.

### The following antibodies were used

β-Actin HRP (1:1000, Santa Cruz Biotechnology (SCBT), sc4778), Cyclin D1 (1:1000, Cell Signaling, #55506), P-Cyclin D1 T286 (1:1000, Cell Signaling, #3300), Cyclin D3 (1:1000, SCBT, sc-56307), Cyclin B2 (1:1000, SCBT, SC-28303), DCAF7 (1:2000, Abcam, ab138490), DYRK1A (1:500, SCBT, sc-100376), DYRK1B (1:1000, SCBT, sc-390417), B-Myb (1:1000, Cell Signaling, 33056), p21 (1:1000, SCBT, sc-6246), p27 (1:1000, SCBT, sc-56338), P-p27 S10 (1:1000, Abcam, ab62364), Rb (1:1000, SCBT, sc-74562), P-Rb S807 +S811 (1:1000, Abcam, ab277774), β-Tubulin (1:500,DSHB, E7-s).

### Generation of stable cell lines

T47D cells overexpressing CDK6 (T47D-CDK6) and cyclin D1/CDK4 (T47D-D1K4) were generated by infecting the cells with lentiviral particles containing the vector pLX304, which carries the open reading frame (ORF) sequence for *CDK6, CCND1* and *CDK4* as described in our previous studies [55, 56]. The positive clones were selected using Blasticidin. To ectopically overexpress cyclin E1, T47D cells were infected with lentiviral overexpression vector, pLentiHygro4TRE3GV5-DEST-CCNE1 containing the ORF for *CCNE1* as described in a previous study [57]. The transduction efficacy was validated by western blotting.

### Cell Proliferation Assay

Cell lines that stably express H2B-GFP were seeded in 96-well TC dish at seeding density of 2500 cells/well and allowed to adhere overnight. Live cell images were taken periodically using IncuCyte S3. Based on the GFP counts the cell proliferation rate was determined over the period of time.

### DepMap analysis

The DepMap analysis was performed directly from the DepMap portal in 2026 (https://depmap.org/portal; Tsherniak et al., 2017). Gene co-dependency analysis was performed using CRISPR gene dependency data from the DepMap Public 26Q3 dataset, with gene dependency scores generated using the Chronos algorithm. Chronos scores were obtained for cancer cell lines and matched by cell line for the two genes of interest. Pearson correlation coefficients were calculated across cell lines to assess the strength and direction of the linear relationship between the dependency scores of the two genes.

### Statistics

Graphing and statistical analyses were performed using GraphPad Prism software. Comparisons between two groups were performed using unpaired two-tailed *t*-tests with Welch’s correction, or one-way analysis of variance (ANOVA) was used where appropriate. Data are presented as mean ± standard deviation (SD). A *p*-value < 0.05 was considered statistically significant. Statistical significance is indicated as follows :* *p* < 0.05, ** p < 0.01, *** *p* < 0.001, and **** p < 0.0001.

## ACKNOWLEDGEMENTS

This work was supported by grants from the National Institutes of Health to S.M.R. (P01 CA254867) and to E.S.K. (R01 CA267647).

## SUPPLEMENTARY FIGURES

## SUPPLEMENTARY FIGURES

**Fig. S1.**
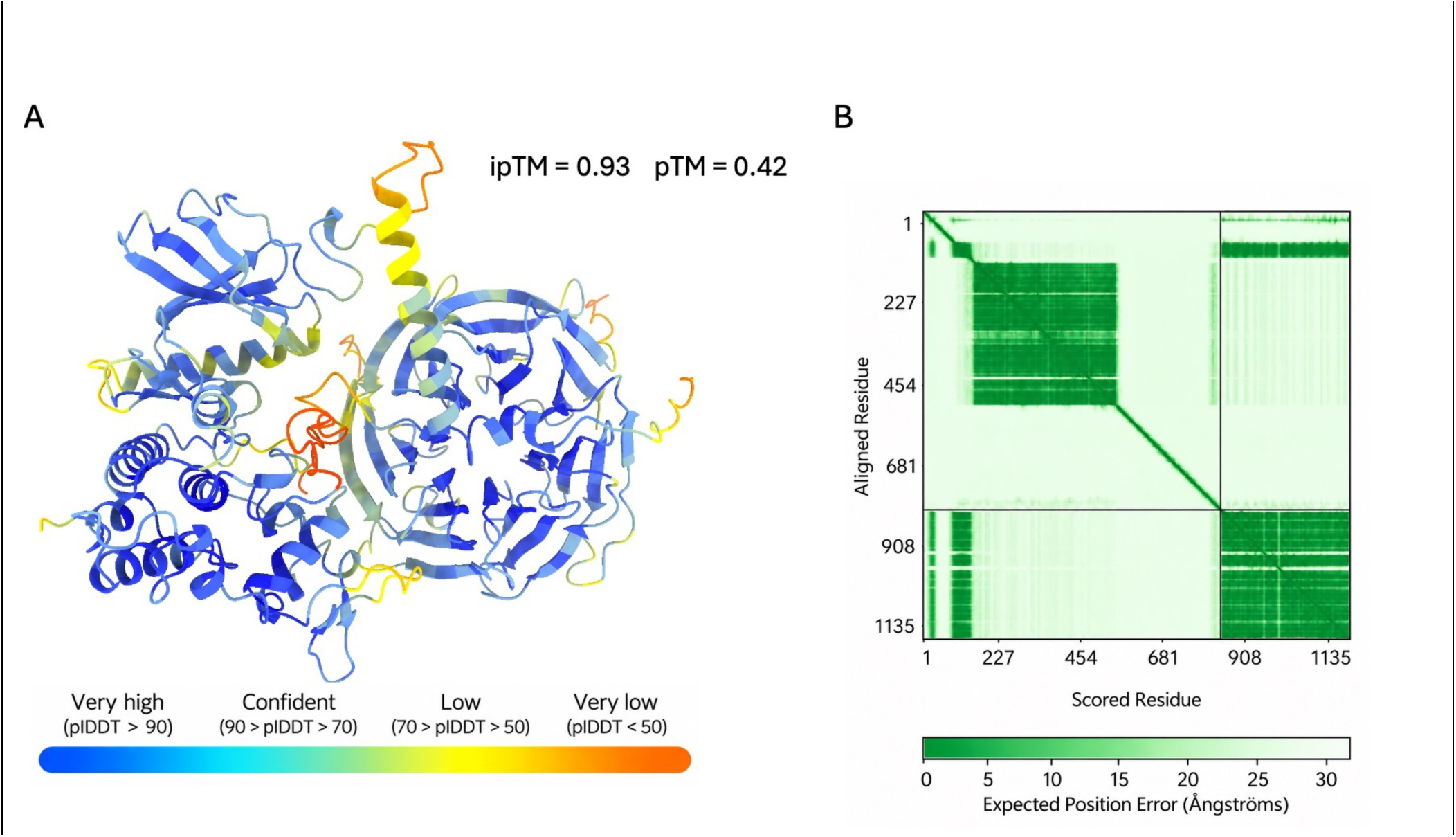
AlphaFold3 modeling of the DCAF7-DYRK1A complex. **A** Top ranked model with the predicted local distance difference test (plDDT) score, which is a measure of model confidence, superimposed on each residue. **B** The per residue predicted aligned error for the DYRK1A and DCAF7 primary sequences. The chains are concatenated in the residue numbering, with DYRK1A first. Notably, only the N-terminal helix in DYRK1A is predicted to be well positioned relative to the DCAF7 domain.

**Fig. S2.**
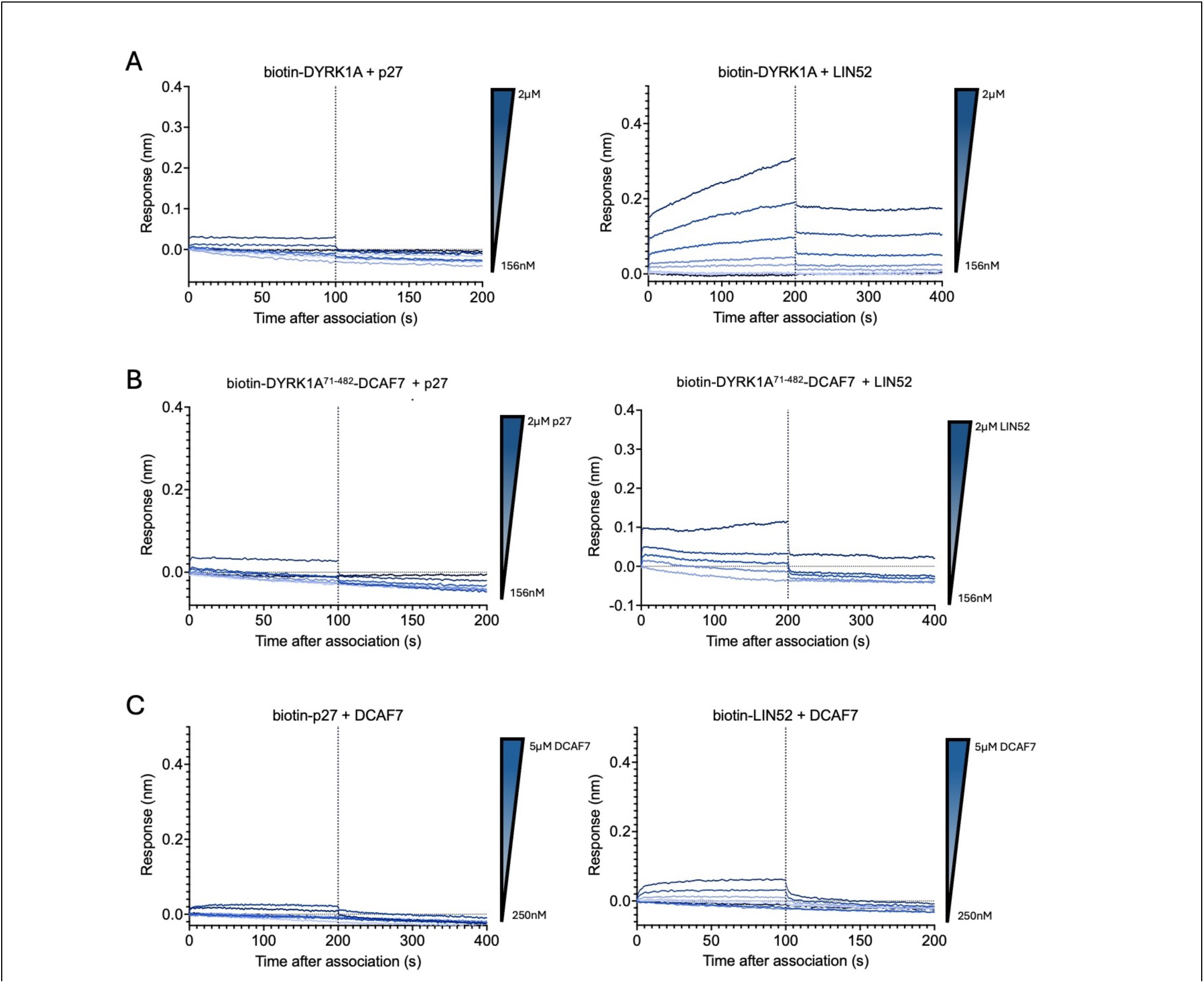
BLI data supporting binding studies of DYRK1A, DCAF7, and substrates. A-C. BLI sensorgrams of sensors pre-loaded with the indicated biotinylated protein and dipped into the indicated analyte. The vertical dotted line denotes start of the dissociation step. Each trace represents a different concentration of analyte.

**Fig. S3.**
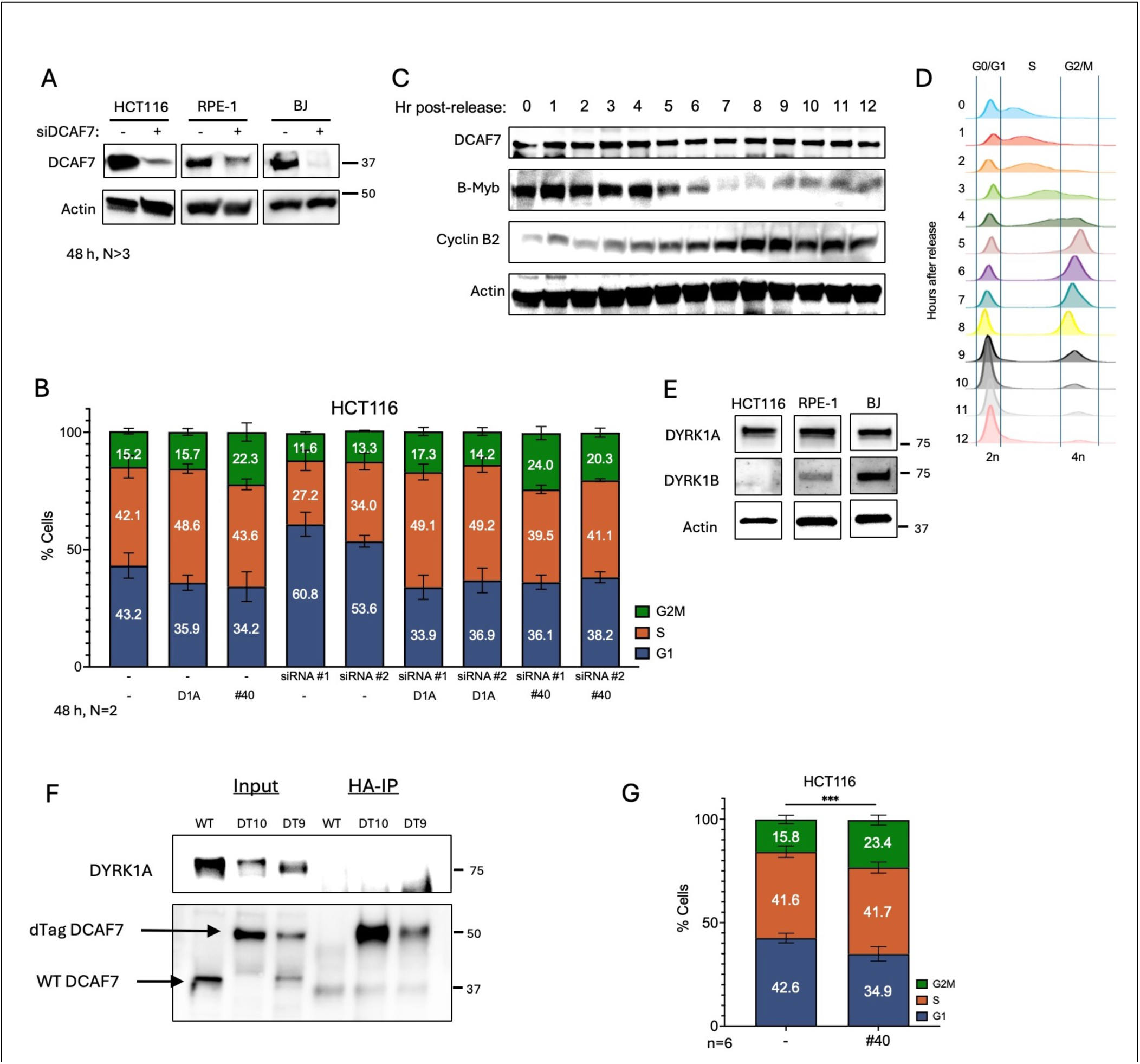
Data supporting cell-cycle analyses in Fig. 3. **A** Western blots of DCAF7 knockdown efficiency in HCT116, RPE-1, and BJ cells. **B** Cell cycle analysis of HCT116 cells with indicated treatments. siRNA#1&2 refer to independent sequences targeting DCAF7. **C** Western blots of thymidine block and release time course in HCT116 cells. **D** DNA content cell cycle analysis of thymidine block and release experiment. **E** Western blots of untreated HCT116, RPE-1, and BJ cells. **F** HA-immunoprecipitation experiment with multiple HCT116 cell lines. DT10 indicates HCT116 clonal cell line where endogenous DCAF7 was homozygously tagged with HA & FKBP12. DT9 has one copy of DCAF7 tagged with HA & FKBP12 and one wild-type copy. DYRK1A was overexpressed for 48h before cell collection. **G** Cell cycle analysis of HCT116 Cells dosed for 48h with DYRK1A inhibitor (#40).

**Fig. S4.**
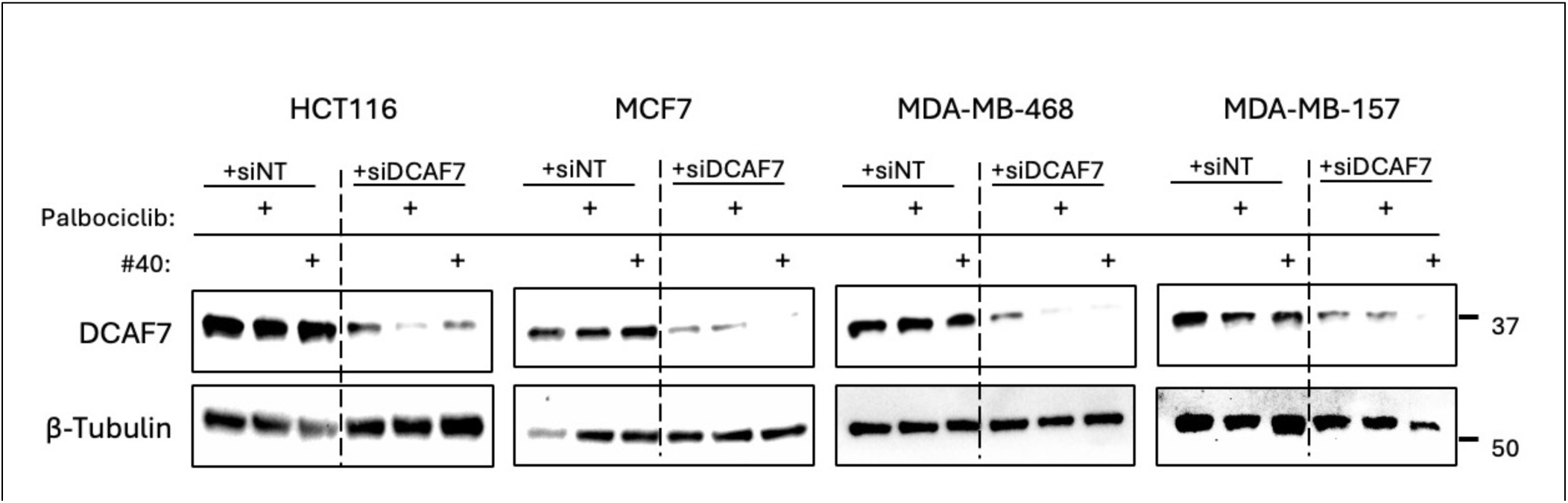
Western blots of DCAF7 knockdown efficiency across cell lines. Samples correspond to experimental conditions in Fig. 4E.

## Notes

### Competing Interest Statement

The authors have declared no competing interest.

